# Deep brain imaging in songbirds with large-field-of-view three-photon microscopy

**DOI:** 10.64898/2026.12.14.774066

**Authors:** Hadas Frostig, Naomi R. Shvedov, Jerome C. Mertz, Benjamin B. Scott

## Abstract

Songbirds are a valuable model system for studying the neural basis of complex learned behaviors. In vivo imaging enables direct observation of the cellular dynamics that support these behaviors, as well as the ongoing remodeling of the underlying neural circuits. However, previous in vivo optical imaging studies through intact brain tissue in songbirds have been limited to depths of ≤ 350 *µ*m, preventing access to deeper neuronal populations involved in song. Here, we overcome this limitation by employing a recently developed large-field-of-view three-photon microscope, achieving cellular-resolution imaging throughout the volume of song nucleus HVC. We capture neuronal migration at a depth of 1 mm below the dura and demonstrate cellular-resolution imaging of the juvenile brain through the intact skull. Together, these results establish this deep-tissue imaging technique as a versatile tool for studying the biology of vocal learning circuits in vivo.

## INTRODUCTION

The remarkable vocal learning abilities of songbirds provide a powerful model for studying the neural mechanisms of sensorimotor learning and control, as well as broader principles of brain development and plasticity, including critical periods for learning and lifelong neurogenesis. Song learning and production rely on a specialized network of interconnected brain nuclei known as the song circuit, of which HVC is a central component^1^. Single-photon fluorescence microscopy and two-photon (2P) microscopy have enabled a range of in vivo studies of the song nucleus HVC, including measurements of learning-associated dendritic spine stabilization^2^, spontaneous and auditory-evoked calcium dynamics^3^, and calcium dynamics during singing in both head-fixed^4,5^ and freely moving birds^6–9^. In addition to its role in motor control, a particularly remarkable feature of HVC is the ongoing recruitment of adult-born neurons into established neural circuits^10–12^, making the songbird brain a valuable model for understanding how learned behaviors and circuit function are maintained despite ongoing cellular remodeling^13,14^. In vivo two-photon imaging has also made it possible to directly observe neuronal migration^15^, a key cellular process underlying this ongoing circuit remodeling, in awake songbirds^16^. However, in the absence of invasive approaches such as microprism implantation or aspiration of overlying tissue, the imaging depths achieved with existing optical methods in the songbird brain have been limited to approximately 300–350 *µ*m below the brain surface^3,15,16^. This limitation precludes imaging throughout the full volume of HVC^15^ and leaves deeper brain structures inaccessible.

In recent years, three-photon (3P) microscopy has become an important tool for imaging structure and function deep within scattering brain tissue^17–20^. The increased penetration depth of 3P microscopy has enabled cellular-resolution imaging of deep brain structures, most notably the mouse hippocampus^21–23^, which is challenging to access with two-photon (2P) microscopy. Two key features of 3P excitation account for this advantage. First, 3P excitation relies on the near-simultaneous absorption of three photons by a fluorophore, allowing excitation at lower photon energies and thus longer wavelengths than those used for 2P excitation. These longer excitation wavelengths reduce tissue scattering and increase the fraction of excitation light that can be focused at depth^24,25^. The second key feature of 3P excitation is the higher-order nonlinear dependence of fluorescence generation on excitation intensity. For a fixed pulse duration and focal spot size, the generated fluorescence intensity *I* scales with the excitation pulse energy *E*_*p*_ as 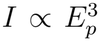 for 3P excitation, compared with 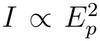 for 2P excitation. This stronger nonlinear dependence confines fluorescence generation more tightly to the focal region, suppressing out-of-focus background fluorescence and improving optical sectioning.

Limitations in excitation-source repetition rate and tissue heating have conventionally constrained the field of view (FOV) over which dynamic biological processes can be imaged in vivo using 3P microscopy^22,23^. Recently, we developed a Large Imaging Field of view Three-photon (LIFT) microscope with a 2-mm-diameter FOV and used it to perform structural and functional imaging at depths *>* 1 mm in the mouse hippocampus^26^.

Here, we establish large-field-of-view three-photon microscopy as a powerful platform for deep, cellular-resolution imaging in the songbird brain. We show that 3P microscopy outperforms 2P microscopy for deep-brain imaging in transgenic zebra finches expressing green fluorescent protein (GFP). Using LIFT, we image the entire volume of HVC in vivo, as well as ventral brain regions at depths of up to 1.2 mm. We further demonstrate that LIFT can be used to track the migration of adult-born cells at a depth of 1 mm within a 2-mm-diameter FOV in vivo. Finally, we demonstrate cellular-resolution in vivo imaging through the intact skull of a juvenile, and evaluate the potential of targeted 3P laser exposure for altering the properties of the songbird brain tissue. Together, these results open new opportunities for investigating cellular dynamics across large and previously inaccessible regions of the songbird brain.

### RESULTS

### 3P microscopy outperforms 2P microscopy for imaging HVC and deeper brain regions

Since, to our knowledge, 3P imaging has not previously been demonstrated in songbirds, we began by comparing the performance of 2P (920 nm excitation light) and 3P (1300 nm excitation light) imaging. We used both modalities to image awake transgenic zebra finches expressing GFP in neural cells^7,16,27^ through an optical window and compared image quality across depths. While cells are barely resolvable at a 400 *µ*m depth with 2P imaging, they continue to be resolvable down to a depth of 1200 *µ*m with LIFT scope (see Fig. 1a). Quantitative comparison of signal-to-background ratio (SBR) indicated that the SBR of the 3P images surpasses that of the 2P images already at a depth of 100 µm (Fig. 1b).

**Figure 1.**
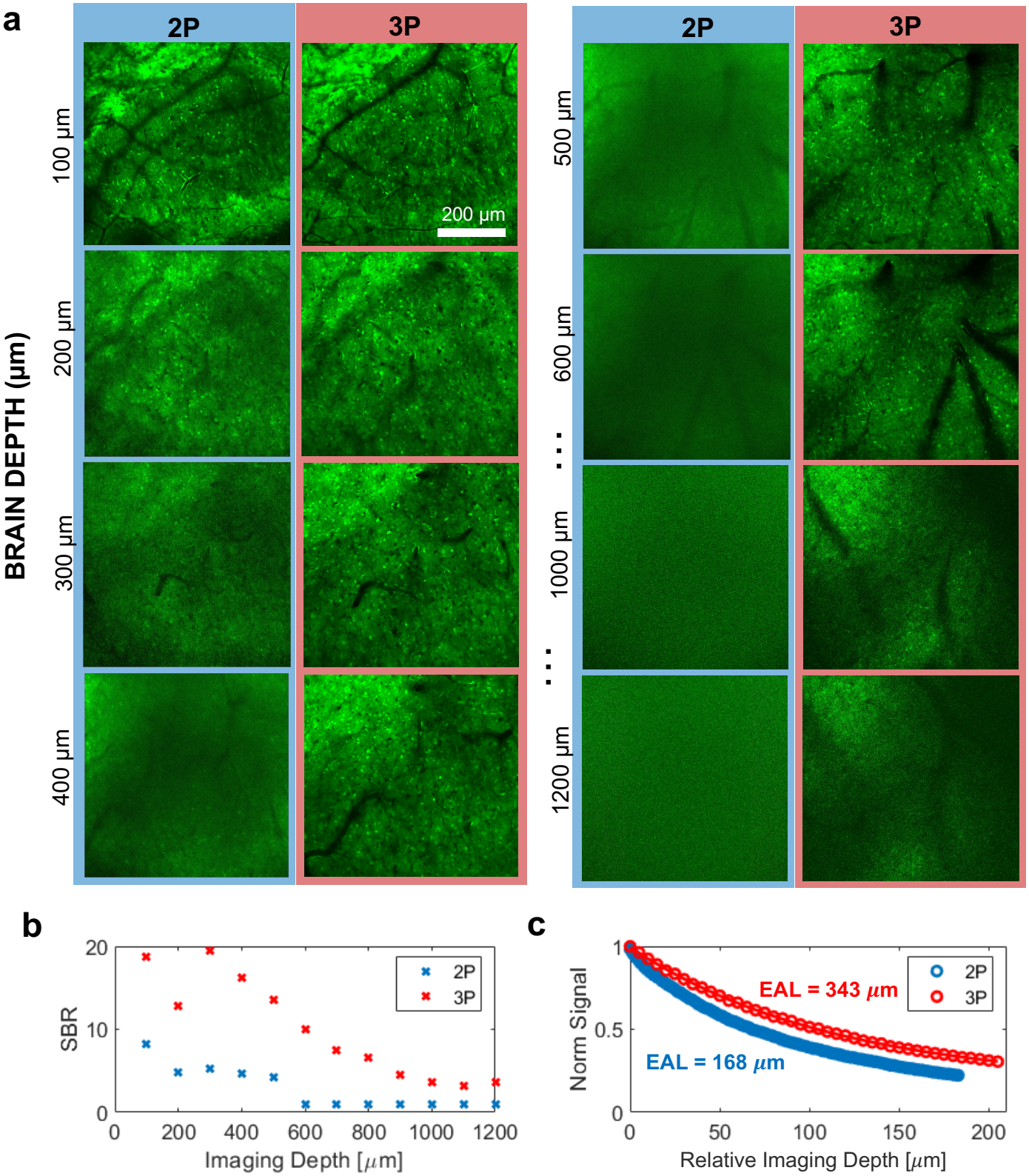
A comparison of the performance of two-photon and three-photon imaging in transgenic songbirds. (a) Images taken at the same depth using 2P and 3P imaging in the same UBC-GFP transgenic zebra finch. Cells are visible down to 1.2 mm in the 3P images but are barely visible at 400 *µ*m in the 2P images. (b) The calculated signal-to-background ratios (SBR) of the images in a. (c) The amount of detected signal at a varying imaging depth and a constant excitation power for 2P (blue circles) and 3P (red circles) imaging, an exponential fit (red and blue lines), and the corresponding estimated effective attenuation length (EAL) of the excitation light. Imaging depths are expressed relative to the initial imaging depth for each modality.

Since the advantage of 3P imaging at depth stems in part from the reduced scattering of its longer excitation wavelength, we measured the attenuation of the excitation light as a function of depth. The attenuation can be calculated from the amount of signal detected as a function of imaging depth at constant excitation power. From these measurements, we estimated an effective attenuation length (EAL)^21^ of 343 *µ*m for 3P excitation, approximately twice that of 2P excitation (Fig. 1c). This finding is consistent with previous comparisons of 2P and 3P imaging performance in mice^25^. Together, these results confirm that the use of 3P microscopy both reduces scattering of the excitation light and reduces the out-of-focus background, compared to 2P microscopy. The close agreement with measurements in mice further suggests that these fundamental advantages of 3P microscopy extend across distinct vertebrate classes and are not specific to a particular species or model system.

### Large-FOV 3P microscopy enables cellular-resolution imaging across the volume of HVC

Next, we evaluated whether LIFT could image the entire volume of HVC. To this end, wild-type zebra finches were injected with DiI in Area X to retrogradely label HVC neurons (Fig. 2a) and implanted with an optical window over the intact brain at the stereotaxic coordinates of HVC. We recorded a 2 × 2 × 0.6 mm volumetric image stack, capturing the full 2-mm-diameter circular optical FOV, using a lateral sampling of 1 *µ*m. To provide structural context around the DiI-labeled cells, we used a broadband emission filter that also transmitted third-harmonic signal from surrounding tissue structures. A side view of the volume (Fig. 2b) shows the lateral ventricle (LV) as a bright horizontal line near the brain surface due to third-harmonic generation. DiI-labeled cells in HVC appear below the LV and remain visible to a depth of approximately 530 *µ*m. Representative planes from this volumetric stack (Fig. 2c-e) show HVC in the anterior portion of the optical window. A 3D rendering reveals the volumetric structure of HVC at single-cell resolution (Fig. 2f). We note that minor clipping of HVC at the anterior edge of the optical window is possible.

**Figure 2.**
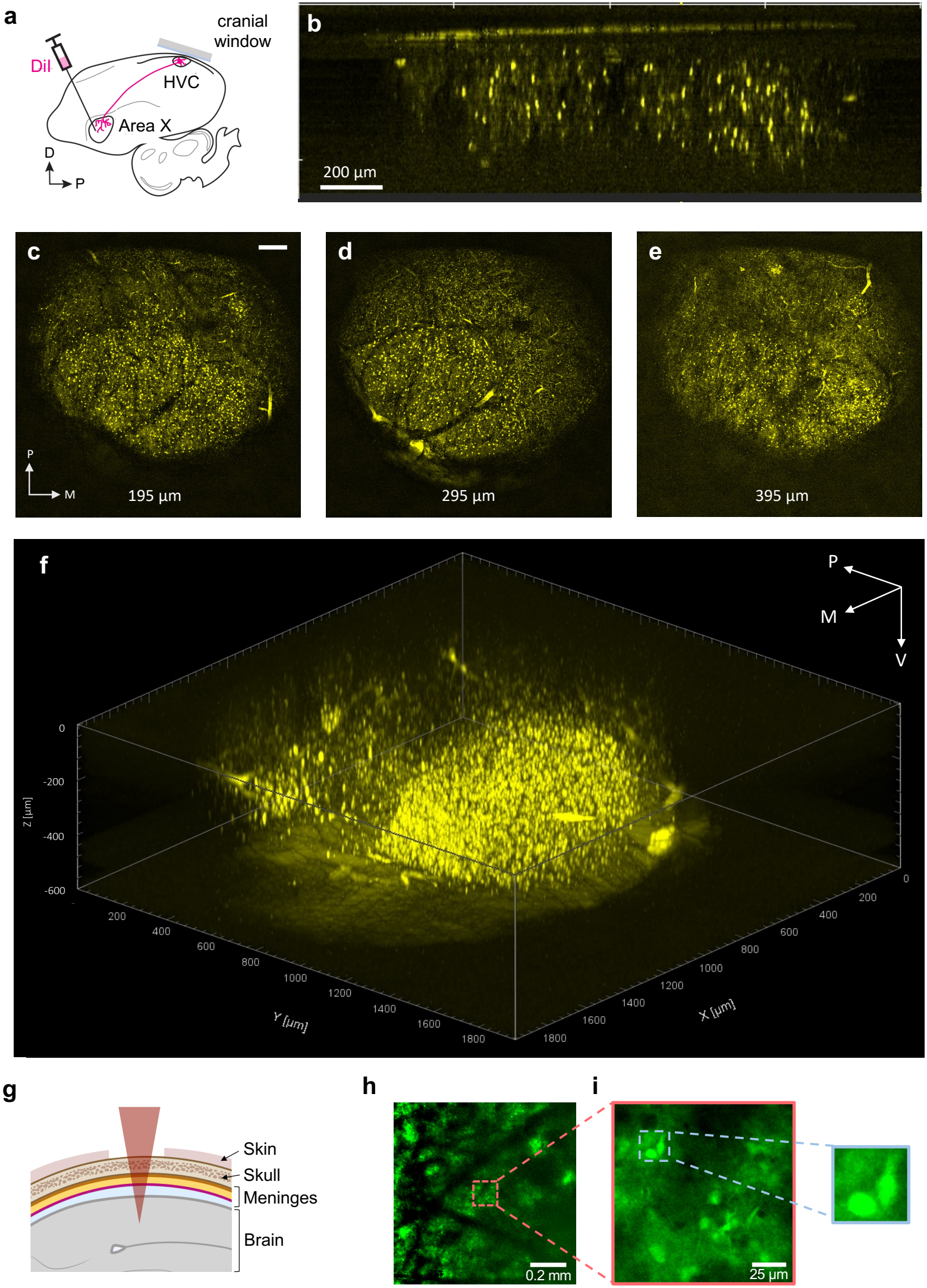
Large FOV volumetric imaging of HVC and through-skull imaging. (a) Surgical preparation for HVC imaging. Neurons in HVC were retrogradely labeled in wild-type zebra finches by injecting DiI into area X, and an optical window was placed over the stereotaxic coordinates of HVC. (b) Side view of the volumetric stack, spanning 2 × 0.6 mm. The lateral ventricle (LV) appears as a bright horizontal line near the top of the image, and HVC extends beneath it to a depth of approximately 530 *µ*m. (c)-(e) Representative images from the volumetric stack, taken at depths 195, 295, and 395 *µ*m, respectively. Scale bar; 200 *µ*m. (f) A 3D rendering of the volumetric stack. HVC can be distinguished by its increased fluorescence in the anterior portion of the field of view. (g) Schematic of acute through-skull imaging preparation. (h) A 3P image recorded through the skull of a juvenile UBC-GFP transgenic zebra finch (5 weeks old), 200 *µ*m below dura. (i) A magnified image acquired at the area indicated by the red box in h. Inset, a magnified view of two example cells in i.

### Through-skull imaging with cellular resolution in transgenic songbirds

An additional advantage of 3P imaging is that its capacity to image through highly-scattering structures could potentially be leveraged to perform cellular-resolution imaging through the intact skull^28^. Since cranial-window surgeries can cause perturbations of brain tissue through increased inflammation^29,30^, mechanical stress and intracranial pressure^31,32^, through-skull imaging can be advantageous. This is particularly relevant for studying superficial structures, including dorsal HVC, the dorsal ventricular zone (a site of adult neurogenesis), and the avian hippocampus. However, while previous ex vivo studies have suggested that the avian skull may permit optical imaging^32–34^, in vivo through-skull imaging has not yet been achieved in avian species. We therefore tested the ability of LIFT to image through the intact skull of the juvenile zebra finch (5-6 weeks old). UBC-GFP birds were anesthetized and head-fixed and an incision was made to the scalp (Fig. 2g). No optical window was implanted; instead, the objective was immersed directly in saline over the exposed skull. Under these conditions, LIFT was able to resolve populations of cell somas, and their proximal processes, 200 *µ*m below dura (Fig. 2h-i). These results provide proof of principle for cellular-resolution imaging of the living avian brain through the intact skull.

### Cell-migration tracking over large FOVs deep in the avian forebrain

Songbirds continue to generate and incorporate neurons into many regions in the forebrain, including HVC, across their lifespan^1,10^. In HVC, newly formed neurons are believed to support behavioral adaptability as well as the stability and repair capacity of the tissue^35^. These adult-born neurons arise from neural stem cells in the ventricular zone (VZ) which lines the lateral ventricle, and migrate over distances of hundreds of micrometers before reaching their final integration sites^36,37^. Recent work has used two-photon microscopy to track and analyze the trajectories of migrating neurons in juvenile and adult transgenic zebra finches^16^. However, neuronal migration tracking through intact brain tissue has so far been limited to depths of up to 350 *µ*m, leaving substantial portions of HVC and the more ventral forebrain unexplored.

To assess the capability of our large-FOV 3P system for tracking cell migration, we implanted UBC-GFP birds with an optical window and performed volumetric time-lapse imaging at depths ranging from 400 *µ*m to 1 mm below the dura (10-minute intervals over 3 hours). LIFT resolved the trajectories of individual migrating neurons over a 2-mm-diameter FOV throughout this depth range, extending neuronal migration tracking to nearly three times the depths previously achieved in the intact songbird brain. A representative image from the deepest time-lapse, acquired in the nidopallium ventral to HVC at 1 mm below the dura (Fig. 3b), shows a large population of cells imaged with high SNR (SNR = 24.8; see methods). Individual migration tracks (Fig. 3d) displayed infrequent long-range jumps (30-min subpanel), consistent with superdiffusive migration patterns reported previously^16^. Migrating cells were observed throughout the field of view (n = 26, Fig. 3e), with individual trajectories spanning 13.6 - 16 *µ*m over the time-lapse duration (Fig. 3f-g, respectively). Despite imaging an approximately 4.5-fold larger volume, we observed substantially fewer migrating cells in the nidopallium ventral to HVC (n = 26 cells over 3 h) than previously reported in the HVC region (n = 75-155 cells per bird), corresponding to an approximately 13–27-fold lower number of migrating cells per unit imaging volume. In contrast, the mean migration speed in the nidopallium ventral to HVC (12.05 ± 5.18 µm/h) was similar to that calculated from the previously published measurements of migration in the HVC region in similarly aged birds^16^ (12.28 ± 8.48 µm/h; see methods). Further measurements are needed to substantiate these observations, as differences in SNR and in cell-tracking procedures during post-processing may have influenced the detection of migrating cells and the estimation of their speeds.

**Figure 3.**
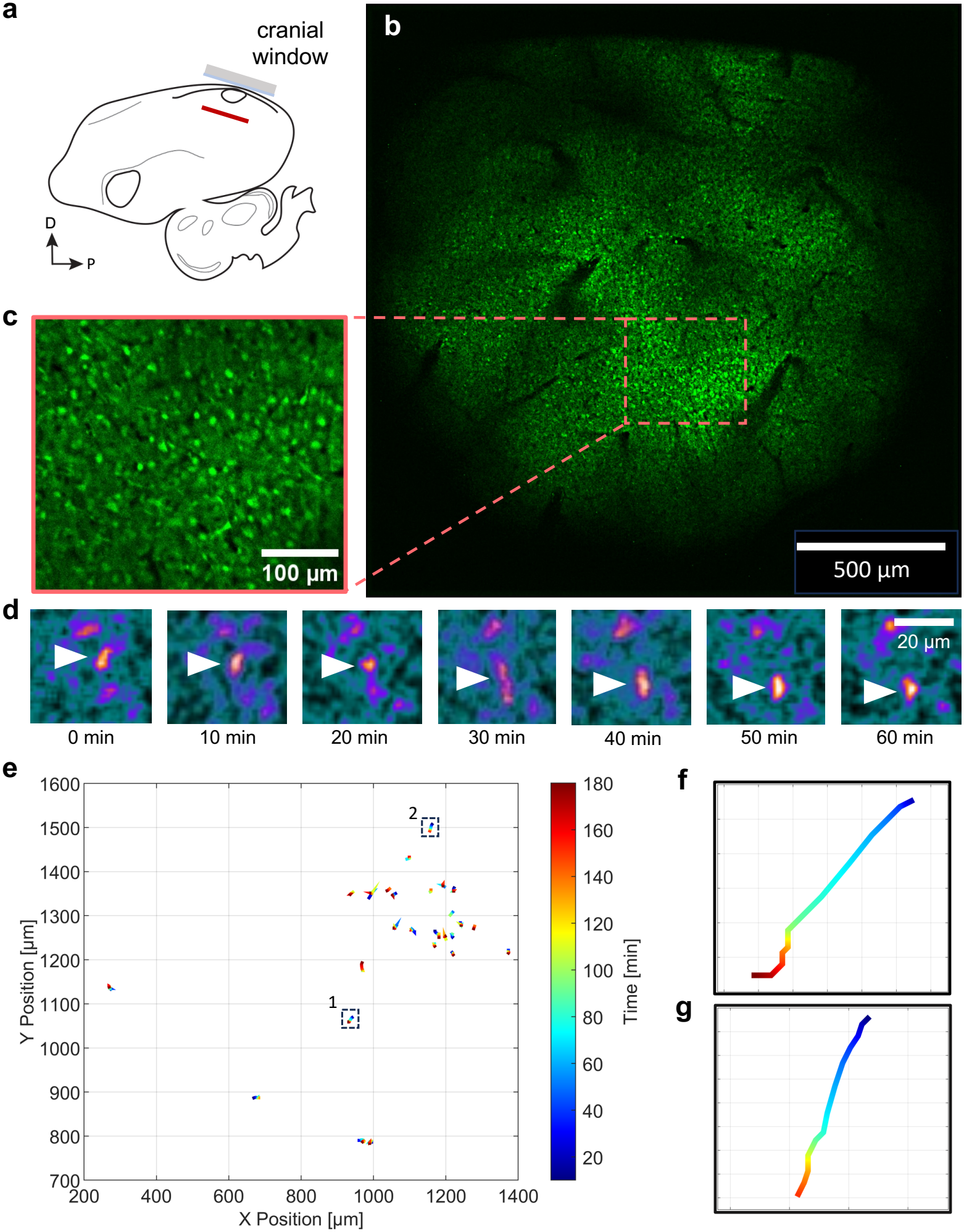
Time-lapse imaging for neuronal migration tracking over large FOVs at a depth of 1 mm. (a) Sagittal schematic of the songbird brain showing the cranial window and the imaging FOV (dark red line). (b) A representative image from a time-lapse experiment, tracking the migration of neurons in the zebra finch brain at a depth of 1 mm over a 2-mm-diameter FOV, and (c) a magnified, frame-averaged view of the region indicated by the pink dashed square in b. (d) Magnified views of an example putative migratory neuron, showing a long-range jump (30-min subpanel) typical of a superdiffusive migration pattern. (e) Cell trajectories for all migratory cells observed during the 3-hour time-lapse. Color indicates elapsed time from the start of the recording. (f) A magnified view of the cell labeled 1 in e; grid = 2 x 2 *µ*m. (g) A magnified view of the cell labeled 2 in e; grid = 5 x 2 *µ*m.

### Effects of targeted 3P laser exposure on individual HVC neurons

Optical excitation during fluorescence microscopy can induce localized changes within the imaged tissue. Although such changes are generally undesirable during imaging, spatially confined optical perturbations can provide a means of probing neural circuit function and repair. We therefore sought to characterize the effects of targeted 3P laser exposure on individual HVC neurons and their surrounding tissue.

To this end, we repeated our cranial-window preparation with DiI labeling of HVC neurons in adult UBC-GFP zebra finches and imaged them using our large-FOV 3P system. After selecting a target cell, we delivered targeted laser exposure by holding the 3P excitation beam stationary over the cell, without x–y scanning, for brief periods of time (see methods). This procedure was repeated across a range of exposure times, pulse energies, and imaging depths. When detectable changes occurred, we observed two distinct cellular responses to targeted laser exposure. The first response, observed most commonly at lower pulse energies, was monophasic, characterized by the disappearance of the targeted cell without detectable changes to the surrounding tissue (Fig. 4a–d). Typically, both the targeted cell body and its process were no longer visible after exposure, whereas adjacent cells remained unchanged (Fig. 4b-c; blue line in Fig. 4d). The second response, observed more frequently at higher focal-plane pulse energies, was biphasic, characterized by an initial increase in detectable signal within the targeted cell, accompanied by a surrounding dark ring (Figs. S1 and S2). When followed for 1 hour after exposure, the targeted cell disappeared, leaving behind residual cellular fragments (Fig. 4e-f). The surrounding dark region persisted beyond the initial phase of the response, affecting a tissue area approximately 30–40 *µ*m in diameter (Fig. 4h). Focal-plane pulse energies below 11 nJ predominantly resulted in disappearance of the targeted cell and its process from the image (Fig. 4i), whereas higher pulse energies increasingly produced an initial increase in fluorescence intensity, particularly above 12 nJ. At intermediate pulse energies of 11–12 nJ, the cellular response showed a dependence on exposure time (Fig. 4j). We also examined the diameter of the affected tissue as a function of pulse energy and total delivered energy, where the latter was calculated as the sum of the energies of all pulses delivered to the targeted cell across single or repeated exposures. We found no detectable changes at pulse energies below 9 nJ, variable responses between 9 and 12 nJ, and consistent tissue changes above 12 nJ (Fig. 4k). Detectable tissue changes were also associated with total delivered energies of 5–12 mJ (Fig. 4l).

**Figure 4.**
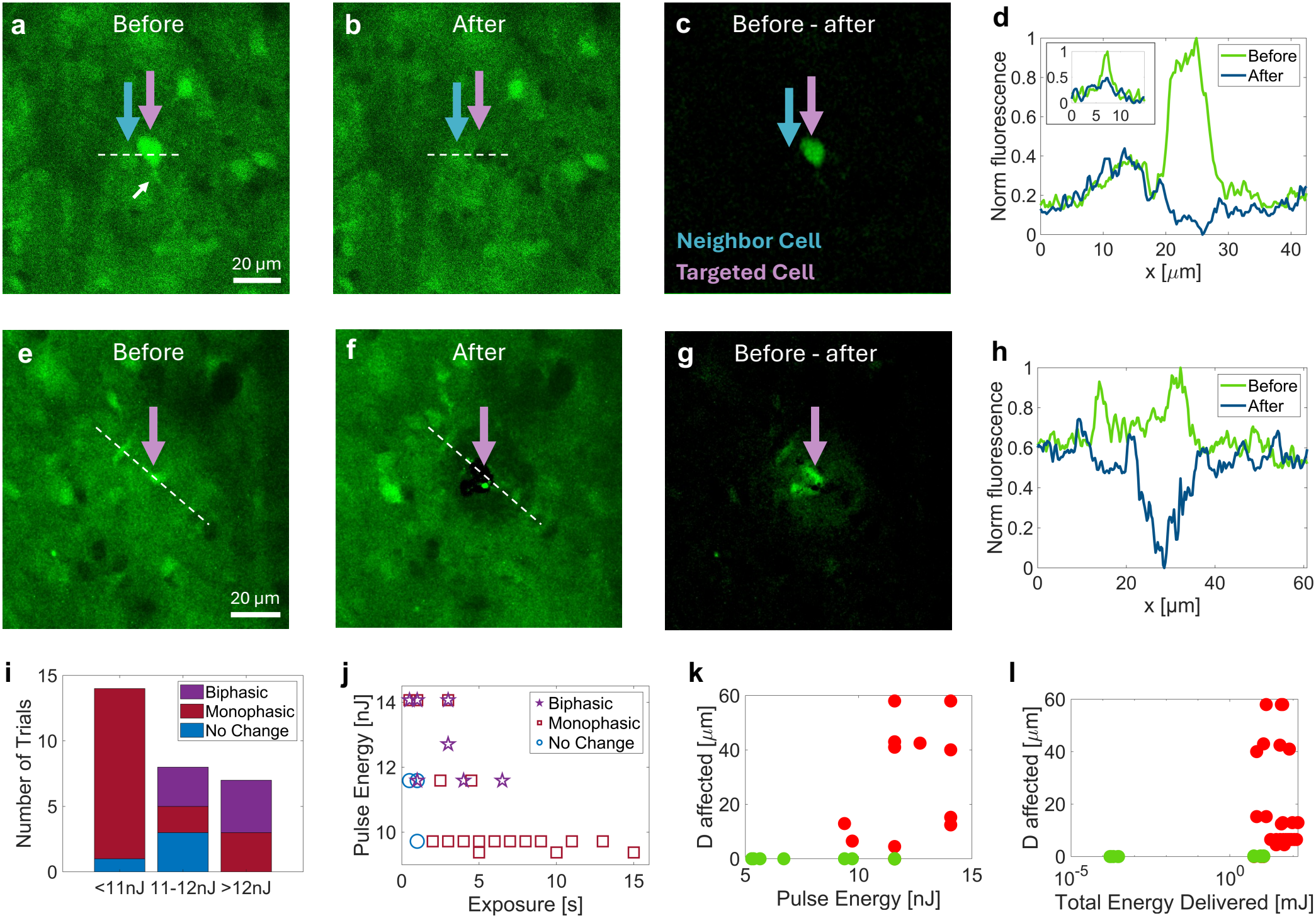
Cellular and tissue responses to targeted three-photon laser exposure in HVC. (a) Image of a targeted neuron in a UBC-GFP zebra finch before laser exposure at lower pulse energy. The targeted cell is indicated by a purple arrow, an adjacent cell by a blue arrow, and a process of the targeted cell by a white arrow. (b) Image of the same region after laser exposure. The targeted cell and its process are no longer visible, whereas the adjacent cell remains unchanged. (c) Pixel-wise difference between the images in a and b. (d) Fluorescence intensity profiles along the white dashed lines in a (green) and b (dark blue). Inset, intensity profiles across the process of the targeted cell before and after laser exposure. (e) Image of a targeted cell before exposure at higher pulse energy. (f) Image of the same region 1h after exposure, showing changes in the targeted cell and surrounding tissue. (g) Pixel-wise difference between the images in e and f. (h) Fluorescence intensity profiles along the white dashed lines before (green) and after (dark blue) exposure. (i) Target-cell outcome by pulse energy at the focal plane. (j) Target-cell outcome by exposure time and pulse energy at the focal plane. (k–l) Diameter of the affected tissue region as a function of focal-plane pulse energy (k) and total delivered energy (l). Green denotes trials with no detectable tissue changes.

## DISCUSSION

The songbird provides a unique opportunity to study how neural circuits acquire, execute, and maintain complex learned behaviors, as well as how these circuits accommodate the ongoing incorporation of newly generated neurons. Addressing these questions requires the ability to monitor and manipulate neuronal populations across large brain volumes while retaining cellular resolution. However, the limited imaging volumes accessible with existing optical methods have restricted our ability to study population-wide neuronal activity and long-range neuronal migration in the intact songbird brain.

In this work, we demonstrated cellular-resolution imaging down to 1.2 mm below the brain surface and neuronal migration tracking across a 2-mm-diameter field of view at depths of up to 1 mm. The large FOV and extended imaging depth provide optical access not only to the entire volume of HVC but also to brain regions ventral to HVC that previously could only be imaged at cellular resolution using invasive approaches. We have previously demonstrated that LIFT microscopy can be used to perform calcium imaging of large populations of neurons (*>*1500) at depths greater than 1 mm in the mouse brain^26^. Building on previous calcium imaging studies of restricted portions of HVC^4,5^, applying LIFT to zebra finches would enable large-scale functional imaging during behavior across the full volume of HVC and in deeper brain regions. Such measurements could provide a more comprehensive understanding of the spatial and temporal organization of song-related neuronal activity within HVC. The extended optical access could also enable comparisons between HVC and neighboring circuits involved in sensory processing and behavior, while potentially providing optical access to deeper song-system nuclei such as RA. The absence of a highly-scattering corpus callosum ventral to the imaging region may allow deeper imaging in the songbird brain compared with the mouse brain.

The extended imaging volume of LIFT also provides new opportunities for characterizing the spatial and temporal dynamics of neuronal migration throughout the adult avian forebrain. The regional differences in migratory cell density observed here, while preliminary, illustrate the potential of LIFT to uncover previously unexplored features of adult neurogenesis beyond HVC. Large-volume imaging provides an opportunity to study neuronal migration across spatial scales, from the dynamics of individual trajectories to population-wide migration patterns spanning multiple brain regions. A complementary advantage of the increased penetration depth of 3P microscopy is the possibility of performing both structural and functional measurements with reduced surgical intervention. In this work, we have shown that LIFT enables cellular-resolution imaging through the intact skull of juvenile zebra finches. This capability could enable calcium imaging and neuronal migration tracking without cranial window implantation, which may be particularly advantageous when studying cellular processes that are sensitive to surgery-induced tissue perturbations. Such an approach is particularly relevant to the study of superficial brain structures, including dorsal HVC and the dorsal ventricular zone, a site of ongoing neurogenesis. Complementing these observational capabilities with targeted optical perturbation would open new avenues for probing the relationship between neuronal recruitment, circuit function, and behavioral stability. The ability to selectively eliminate individual neurons throughout HVC would enable studies of their roles in the song circuit, how adult neurogenesis contributes to recovery from injury, and how song memory is maintained during the recovery process^38^. Focused optical excitation has previously been used to sever blood vessels^39,40^ and axons^41–43^, as well as to ablate individual cells in a range of animal models^38,44–46^. However, because targeted photoablation requires sufficient imaging contrast, 2P ablation in the songbird brain is restricted to the depths accessible to 2P imaging, approximately 300–350 *µ*m below the brain surface. Here, we demonstrated the ability of focused 3P excitation to induce localized changes in individual HVC neurons and, under certain conditions, their surrounding tissue. Our results, particularly the biphasic response, are consistent with single-cell photoablation, although the precise nature of the underlying cellular changes remains to be established. The prospect of combining targeted photoablation with longitudinal large-volume imaging is particularly appealing in the context of lifelong neurogenesis in songbirds. Potentially, localized lesions ranging from single-cell ablations to larger population-level lesions could be induced using LIFT throughout HVC or in adjacent regions, and neuronal migration could be tracked immediately afterward to visualize the repair process. Combining such experiments with calcium imaging during quiet wakefulness, sensory stimulation, or head-fixed behavioral tasks^3,5^ could further reveal how structural remodeling contributes to the recovery of neural circuit function.

Together, these capabilities open new avenues for studying how neural circuits operate, adapt, and remodel across large spatial scales in the intact songbird brain.

## RESOURCE AVAILABILITY

### Lead contact

Requests for further information and resources should be directed to and will be fulfilled by the lead contacts, Benjamin B. Scott and Hadas Frostig.

## ACKNOWLEDGMENTS

The authors would like to thank Sina Analoui, Theresia Dafalias and Ava Ulmer (Boston University) for help with bird preparation and handling, John T. Giblin (Boston University) for help with image analysis, and Prof. David Boas (Boston University) for his advice and support. Research reported in this publication was supported by award R01 NS116139 from the National Institutes of Health (NIH), by the Neurophotonics center in Boston University, and by the Research Corporation for Science Advancement. H.F. was supported by Israel National Postdoctoral Award Program for Advancing Women in Science and by the American Committee for Weizmann Institute of Science Award.

## AUTHOR CONTRIBUTIONS

Conceptualization, H.F. and B.B.S.; methodology, H.F., N.R.S., J.C.M., and B.B.S.; Data collection, H.F. and N.R.S.; writing-original draft, H.F.; writing-review & editing, H.F., N.R.S., J.C.M., and B.B.S.; funding acquisition, H.F., J.C.M., and B.B.S.; supervision, J.C.M. and B.B.S.

## METHODS

### Experimental model and study participant details

All animal procedures were reviewed and approved by the Boston University Institutional Animal Care and Use Committee (IACUC; Protocol #201800577), and were performed in accordance with National Institutes of Health guidelines. Zebra finches were maintained under standard housing conditions with a 12 h light/12 h dark cycle and ad libitum access to dry food and water. Both male and female birds, ranging in age from 35 to 480 days post-hatch, were included in the study. All birds were bred at Boston University. The UBC-GFP transgenic zebra finch line was originally established by Agate *et al*.^27^ using lentiviral-mediated transgenesis and subsequently characterized by Shvedov *et al*.^16^ for in vivo imaging of neuronal migration. To obtain GFP-expressing birds of known age for the present study, wild-type birds were paired with heterozygous UBC-GFP transgenic mates. Progeny were screened for GFP expression using 440–460 nm blue illumination and 500 nm long-pass filter glasses (Nightsea). In hatchlings, green fluorescence was visible throughout the body, whereas in juveniles and adults GFP expression was most readily detected around the eye.

### Method details

#### Excitation Source

The excitation source was a wavelength-tunable optical parametric amplifier (Opera-F, Coherent), pumped by a femtosecond amplifier (Monaco, Coherent). The Opera-F was operated at a 1300 nm wavelength and a 1 MHz repetition rate, and produced an output power of up to 1.8 W with *∼*50 fsec pulses. Pulse width was measured with an autocorrelator (FSAC, Thorlabs) which measured predominantly third-harmonic signal and therefore the pulse width was calculated using the formula for a third-order autocorrelation trace. Pulse dispersion from the optics within the laser, as well as from the optics of the microscope, was compensated using a home-built single-prism compressor^47^. The excitation power was controlled using a half-waveplate on a motorized rotation stage and a polarizing beamsplitter cube.

#### LIFT microscope setup

The LIFT microscope was described in detail in a previous work^26^ (for a schematic of the setup see Fig. S3). Briefly, the excitation light was point-scanned over the sample using our custom-built scanner. The scanner is composed of three high-performance galvanometers (Saturn 5, ScannerMax) conjugated to one another in a ‘4f’ configuration using two pairs of identical wide FOV scan lenses (LSM54-1310, Thorlabs). The beam exiting the scanner was expanded to fill the back aperture of the objective using another scan lens (LSM54-1310, Thorlabs) and a tube lens (TL200-3P, Thorlabs). Excitation light was focused onto the sample by a water-dipping objective with a 0.8 numerical aperture and a 3 mm a working distance (CFI75 LWD 16X W, Nikon). The imaging subject’s transverse position was varied with a motorized stage (PLS-XY, Thorlabs) and its axial position was varied by scanning the position of the objective using another motorized stage. The signal was epicollected through the objective and then separated from the excitation light by a dichroic beam splitter (FF665-Di02-25×36, Semrock). To block background signals from the sample during GFP imaging (Figs. 1, 2h-i, 3, and 4), we used a GFP bandpass filter (520/70BP, 87-749, Edmund) before the detection optics. During DiI imaging (Fig. 2b-f), we used a broader bandpass filter (550/200BP, FF01-550/200 Semrock). The 3P signal was detected with a hybrid photodetector (R11322U-40, Hamamatsu), and the current was converted to voltage and amplified using a transimpedance amplifier (HCA-400M-5K-C, Femto). Analog-to-digital conversion was performed by a data acquisition card (ThorDAQ, Thorlabs) and the sampling was gated (*∼*1 ns gate width) and triggered by a reference signal from the laser. ThorImageLS 4.3 (Thorlabs) was used to control image acquisition and was custom modified to enable imaging on the turnaround portion of the galvanometer motion.

#### Two-photon imaging system

Bird 2P images (Fig. 1a) were acquired using a commercial 2P microscope (Bruker Corporation, Prairie View Software). The excitation source was a tunable ultrafast laser (InSight X3, Spectra-Physics) delivering 120 fs pulses at a center wavelength of 920 nm and a repetition rate of 80 MHz. Imaging was performed with the same objective as 3P imaging (CFI75 LWD 16X W, Nikon).

#### Data acquisition and processing

Key image acquisition parameters, including excitation powers, are summarized in Supplementary Table 1.

Bird 2P images (Fig. 1a) were acquired over an 800 x 800 *µ*m FOV, with 0.79 *µ*m lateral sampling, and a 1.4 *µ*s dwell time. The excitation powers were 50 - 150 mW at the brain surface. Bird 3P images (Fig. 1a) were acquired over a 2-mm-diameter FOV, with 1 *µ*m lateral sampling, and a 4 *µ*s dwell time. The excitation powers were 11 - 98 mW on the brain surface. For both the 2P and the 3P images, two frames were averaged for each image. For visual comparison, the bleach correction plugin in Fiji was used on the z-stacks presented in Fig. 1a, to normalize fluorescence intensities of images taken at different depths.

The volumetric image stack (Fig. 2b-f) was acquired by scanning a 2 x 2 x 0.6 mm volume, with 1 *µ*m lateral sampling, and a 4 *µ*s dwell time. The excitation powers were 4 - 56 mW at the brain surface. 10 frames were averaged for each image.

To observe neuronal migration, z-stacks were repeatedly acquired over time to generate volumetric time series over a period of 3 hours. A volume of 2000 x 2000 x 20 *µ*m was scanned in axial steps of 5 *µ*m. For the time-lapse experiment performed at a depth of 1 mm and presented in Fig. 3, the excitation power at the brain surface was 152 mW. Each image was averaged over 3 frames, resulting in a total of 4.5 min acquisition time per volume per time point. Between time points the laser was shuttered for 5.5 min to reduce heating. A total of 19 time points were acquired. The z-stack for each timepoint was processed to correct drift artifacts and reduce background fluorescence from widespread GFP expression. First, the background fluorescence was eliminated with a high-pass Gaussian filter and a rolling ball background subtraction in Fiji. Drift artifacts were then corrected using the ‘Correct 3D Drift’ Fiji plug-in. The standard deviation projection of the processed z-stack for each time-point was used to create a time-lapse movie of a single projected plane. Finally, the bleach correction Fiji plug-in was used to normalize fluorescence across the time-lapse. Migrating cells were identified using the ‘TrackMate’ plug-in in Fiji. The image presented in Fig. 3b corresponds to one representative time point, and the image presented in Fig. 3c is an average over all time points.

Large FOV through-skull images (Fig. 2h) were acquired over a 1 x 1 mm FOV, with 0.48 *µ*m lateral sampling and a 4 *µ*s dwell time. The skull surface was illuminated with 67 mW excitation power and images were averaged over 4 frames. Background correction was performed by dividing the image by a heavily smoothed replica of itself. The resulting image was then median-filtered in ImageJ to remove shot noise. Small FOV through-skull images (Fig. 2i) were acquired over a 130 x 130 *µ*m FOV, with 0.25 *µ*m lateral sampling and a 4 *µ*s dwell time. The skull surface was illuminated with 86 mW excitation power. Images were averaged over 40 frames and median filtered in ImageJ.

To examine the effects of targeted 3P laser exposure on individual neurons, imaging was first performed over a 125 x 125 *µ*m FOV, with 0.24 *µ*m lateral sampling and a 4 *µ*s dwell time. A targeted cell was chosen and the excitation power was adjusted. The sample was then briefly illuminated with the beam held stationary over the center of the targeted cell for 0.5 - 4s. The sample was reimaged using the same imaging parameters immediately after targeted laser exposure and at follow-up time points up to 1 hour post-exposure. Laser exposures were performed at depths ranging from 182 to 400 *µ*m, with laser power adjusted to maintain comparable pulse energies at the focal plane. For simplicity, the cumulative exposure time is reported for repeated trials of the same cell (Fig. 4j).

#### Imaging protocols and surgical procedures

Surgical procedures for cranial window implantation were adapted from Shvedov *et al*., 2024^16^. Stereotaxic surgery was performed on a 940 digital frame (Kopf Instruments) with a 914 small bird adapter. Anesthesia was maintained with 1–2% isoflurane in oxygen. For cranial window implantation, a 3 mm diameter craniotomy centered on the stereotaxic coordinates of HVC was performed in both male and female birds (relative to the bifurcation of the midsagittal sinus: head angle 35°, 0.3 mm anterior, 2.1 mm lateral). The cranial window consisted of a round coverglass (3 mm circular, #1, Thomas Scientific) bonded to a stainless steel cannula (304 S/S Tubing .125” OD x .115” ID x 0.019”; Ziggy’s Tubes and Wires, Inc., Sparta, TN) with UV-curing optical adhesive (#61, Norland). The window was placed over the exposed dura. Imaging was performed 2-4 weeks after surgery in head-fixed, body-restrained, unanesthetized animals. Headplates were attached magnetically to a custom kinematic fixation system^48^ mounted on a goniometric stage (Thorlabs), while the animal was restrained in a custom foam restraint. A custom 3D-printed conical well was fastened to the headplate with silicone elastomer to hold water.

For through-skull imaging, animals were anesthetized with isoflurane (3% in oxygen for induction, and 1.5–2% for imaging) and head-fixed using ear bars. The feathers were removed and a midsagittal incision was made to the scalp. After skull exposure, silicone elastomer was used to create a hydrophobic barrier around the incision and sterile phosphate-buffered saline was applied to the skull, which also served as the immersion fluid for the microscope objective. The animals were then imaged through the scalp incision, without further surgical intervention.

### Quantification and statistical analysis

For the 2P/3P SBR comparison, any dark counts in the images were first estimated from a dark image and subtracted out. The signal and background were then calculated as the 90^th^ and 1^st^ percentiles of pixel intensities at each imaging plane respectively, after cropping out dark areas of the image. In the 2P images, deeper planes were assigned an SBR of 1, as there was no discernible signal in the image. To estimate the 2P attenuation length, images were taken between 30 - 260 *µ*m depth, in steps of 0.2 *µ*m, with a constant excitation power of 50 mW on the brain surface. To estimate the 3P attenuation length, images were taken between 100 - 350 *µ*m depth, in steps of 5 *µ*m, with a constant excitation power of 15 mW on the brain surface. The effective attenuation lengths (EALs) were obtained by fitting the depth-dependent fluorescence signal to 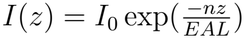, where *n* = 2 for 2P excitation and *n* = 3 for 3P excitation.

For the calculation of the signal to noise ratio (SNR) of Fig. 3b, the noise was taken to be the standard deviation of the pixel values in areas of the image within the optical FOV that do not exhibit fluorescence (mostly the shadows of blood vessels), whereas the signal was taken to be the mean pixel value of the segmented cell bodies of 10 representative bright cells.

Neuronal migration speeds were calculated by dividing the distance traveled between consecutive time points by the corresponding time interval. Migration speeds are reported as the mean *±* standard deviation (SD) of all speed measurements pooled across cells and time points. To compare neuronal migration speeds in the nidopallium ventral to HVC with those in the HVC region, we used previously published two-photon imaging data (Supplementary tables 3 and 4 in Shvedov *et al*. 2024^16^) from three birds of comparable age to those used in the present study (grey3L, lime12, and pink61).

