## Supplementary Material for "Deep brain imaging in songbirds with large-field-of-view three-photon microscopy"

### Supplementary Fig. 1: Time course of the biphasic cellular response to targeted 3P laser exposure

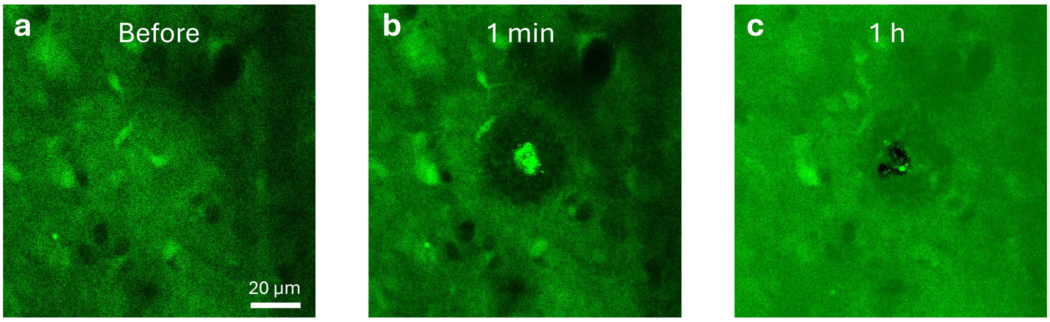

(a) Targeted neuron before laser exposure. (b) Image of the same region, 1 minute after exposure. (c) Image of the same region, 1 hour after exposure.

### Supplementary Fig. 2: Examples of cellular responses to targeted 3P laser exposure

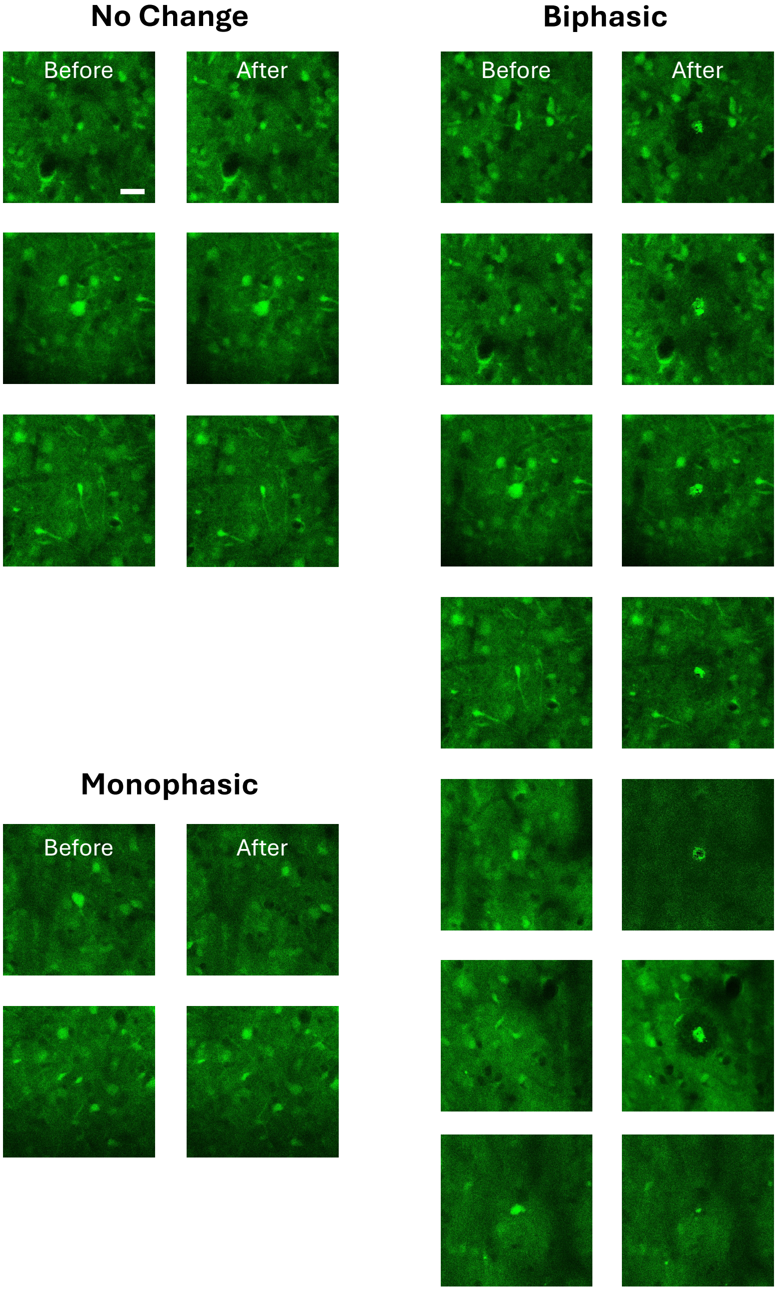

Examples of trials of the three types of outcomes: no change, monophasic, and biphasic. Within each image pair, the left image shows the targeted neuron prior to laser exposure and the right image shows the same region shortly after exposure. The targeted neuron is centered in all images. Scale bar; 20 $\mu$m.

### Supplementary Fig. 3: LIFT microscope diagram

| | |
|---|---|
| **SRC** | Excitation source |
| **λ/2** | Half-wave plate |
| **PBS** | Polarizing beam splitter |
| **P** | Prism |
| **RR** | Retroreflector |
| **PM** | Pick-off mirror |
| **G** | Galvanometer scanner |
| **L** | Lens |
| **OBJ** | Objective |
| **DBS** | Dichroic bean splitter |
| **F** | Bandpass Filter |
| **HPD** | Hybrid photodetector |
| **TA** | Transimpedance amplifier |
| **DAQ** | Data acquisition system |
| **ATT** | Variable attenuator |
| **COMP** | Prism compressor |
| **DET** | Detection module |

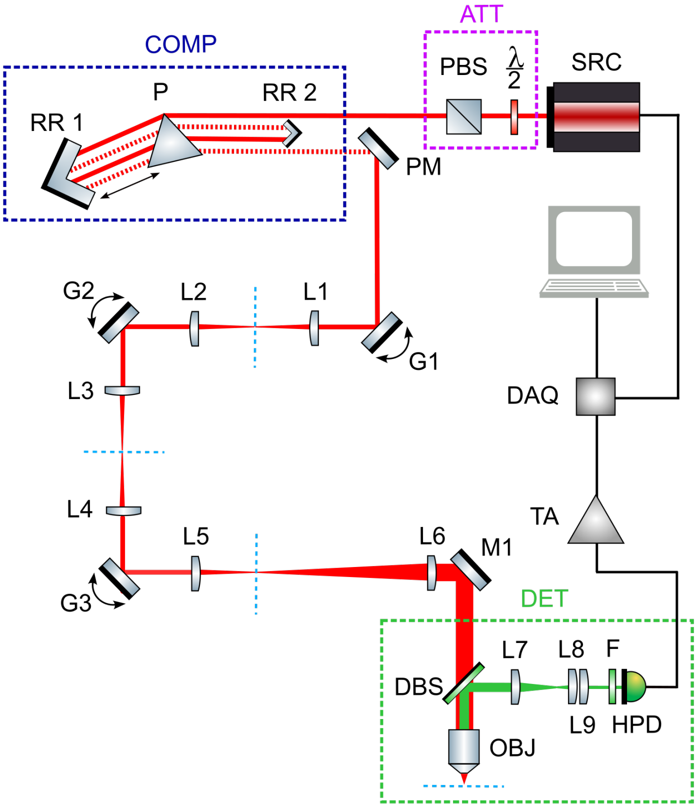

A detailed schematic of the experimental setup. ATT = variable power attenuator, COMP = single prism pulse compressor, DET = detection module. Dotted beam paths are elevated above the solid paths (RR2 translated the beam upward[1]). For further details on the microscope see Frostig *et al.*[2].

### Supplementary Table 1: Image acquisition and targeted 3P laser exposure parameters

| Figure | Application | Depth [μm] | PO power [mW] | Power on brain [mW] | Dwell time [μs] (# of pulses) |
|---|---|---|---|---|---|
| 1 | Two-photon imaging | 0 - 1000 | 50 - 150 | 50 - 150 | 1.4 (112) |
| 1 | Three-photon imaging | 0 - 1200 | 15 - 120 | 11 - 98 | 4 (4) |
| 2b - f | HVC structural imaging | 0 - 600 | 5.3 - 71 | 4 - 56 | 4 (4) |
| 2h - i | Through-skull imaging | 200 | 91 - 116 | 67 - 86 (on skull) | 4 (4) |
| 3 | Migration time-lapse | 1000 | 185 | 152 | 4 (4) |
| 4 | Single-cell targeting | 182 - 400 | 280 - 680 | 16 - 39 | N/A |

Summary of the experimental parameters used for imaging and targeted laser exposure in the experiments presented in the main text. Due to the power absorbed in the immersion water for 1300 nm light, both post-objective (PO) powers and the powers on the brain (or skull) surface are listed.
